# Klotho preserves diaphragm sarcolemmal integrity and protects against contraction-induced injury in the *mdx* mouse model of Duchenne muscular dystrophy

**DOI:** 10.64898/2026.12.11.773352

**Authors:** Akanksha Agrawal, Cyan Cosby, Juan F. Villa, Paul S. Hafen, Michelle Wehling-Henricks, James G. Tidball, Makoto Kuro-O, Jeffrey J. Brault, Steven S. Welc

**Affiliations:** Department of Anatomy, Cell Biology & Physiology, Indiana University School of Medicine, Indianapolis, IN; Department of Anesthesiology, UT MD Anderson Cancer Center, Houston, Texas; Department of Integrative Biology and Physiology, University of California, Los Angeles, California; Department of Pathology and Laboratory Medicine, University of California, Los Angeles, California; Division of Mineral Metabolism, Center for Molecular Medicine, Jichi Medical University, Shimotsuke, Japan; Indiana Center for Musculoskeletal Health, Indiana University School of Medicine, Indianapolis, IN

**Author notes:** Address correspondence: Steven S. Welc Department of Anatomy, Cell Biology & Physiology Indiana University School of Medicine 635 Barnhill Drive, Room 332 Indianapolis, IN 46202.

**Keywords:** Klotho, Duchenne muscular dystrophy, diaphragm, sarcolemmal integrity, contraction-induced injury, utrophin, oxidative stress, fibrosis

## Abstract

Duchenne muscular dystrophy (DMD) is a progressive muscle wasting disease in which inflammation-driven molecular changes contribute to pathology, including a marked reduction in muscle Klotho expression that persists throughout disease progression. Although Klotho overexpression reduces dystrophic skeletal muscle pathology, the mechanisms underlying these benefits remain unclear. We examined the effects of Klotho overexpression on sarcolemmal integrity, muscle remodeling, and function in the diaphragm of *mdx* mice, a muscle with severe and progressive pathology. Klotho overexpression provided sustained protection against sarcolemmal damage across acute, reparative and advanced stages of disease. Consistent with reduced muscle injury, centrally nucleated fibers were decreased at 1 month of age and embryonic myosin heavy chain (eMyHC)-positive fibers were reduced at 1, 3, and 18 months. Klotho preserved myofiber size, reduced the prevalence of small fibers, and markedly attenuated diaphragm fibrotic remodeling, reducing collagen deposition and suppressing profibrotic gene expression (*Col1a1, Col3a1, Col5a3,* and *Fn1*). Klotho overexpression also attenuated contraction-induced force loss and improved both diaphragm contractile performance and grip strength. These functional benefits were accompanied by increased sarcolemmal localization of utrophin, α– and β-dystroglycans, a shift toward a more oxidative myofiber phenotype, and reductions in superoxide, oxidative damage, and apoptosis. Together, these findings demonstrate that Klotho overexpression preserves sarcolemmal integrity, improves diaphragm function, and attenuates pathological remodeling in *mdx* mice, suggesting that preservation of sarcolemmal integrity and resistance to contraction-induced injury are important contributors to the protective effects of Klotho in dystrophic muscle.

## Introduction

Duchenne muscular dystrophy (DMD) is an X-linked neuromuscular disease caused by mutations in the dystrophin gene (1). Together, dystrophin and the dystrophin-associated protein complex (DAPC) connect the actin cytoskeleton to the sarcolemma and surrounding extracellular matrix, helping stabilize the myofiber membrane during contraction (2). Although dystrophin loss and the resulting membrane instability are primary drivers of myofiber injury in DMD, secondary pathological processes substantially influence disease progression. Dystrophin deficiency also disrupts DAPC-associated signaling, including sarcolemmal localization of neuronal nitric oxide synthase (nNOS) and syntrophin-dependent pathways that regulate skeletal muscle homeostasis (3–5). Impaired dystrophin-dependent nitric oxide (NO) signaling is associated with increased histone deacetylase 2 (HDAC2) activity, which suppresses expression of follistatin, a pro-myogenic factor that supports muscle repair (6, 7). Together, these findings indicate that dystrophin deficiency contributes to pathology by increasing susceptibility to injury, disrupting signaling pathways, and reducing expression of protective factors that support muscle homeostasis and regeneration.

Klotho is a pleiotropic protein that supports skeletal muscle maintenance and regeneration (8–10), and its expression is markedly reduced in dystrophic muscle. In *mdx* mice, muscle *Kl* expression is comparable to that of wild-type (WT) mice before pathology onset but declines by more than 80% following the acute onset of disease and remains persistently low through 24 months of age (9, 11). *KL* expression is likewise reduced in muscle biopsies from individuals with DMD (9). This muscle-specific loss of *Kl* coincides with increased expression of proinflammatory cytokines *Tnfa* and *Ifn*γ and is accompanied by epigenetic changes, including increased DNA methyltransferase 1 expression, increased CpG methylation of the *Kl* promoter, and enrichment of the repressive histone mark H3K9me2 (9, 11). In myotubes, TNFα and IFNγ directly suppress *Kl* expression, while menadione-induced oxidative stress reduces *Kl* mRNA and increases H3K9me2 enrichment at the *Kl* locus (9, 11). Together, these findings suggest that inflammatory cytokines and oxidative stress may contribute to the persistent reduction of *Kl* expression during disease progression.

The pathological significance of reduced Klotho expression in muscular dystrophy is supported by studies demonstrating beneficial effects of Klotho overexpression in *mdx* mice. Restoring Klotho expression improved survival and functional performance, while increasing muscle mass and fiber size, preserving the muscle progenitor cell pool, and reducing fibrosis during advanced stages of disease (9). These findings are consistent with broader evidence that Klotho regulates skeletal muscle homeostasis and regeneration. Muscle *Kl* expression declines with aging, and supplementation restores muscle progenitor cell bioenergetics and enhances regeneration in aged muscle (10). Similarly, Klotho promotes myogenesis and muscle growth following acute injury, whereas Klotho deficiency impairs muscle progenitor cell differentiation and regeneration (8, 12). Beyond its effects on regeneration, Klotho deficiency promotes neuromuscular junction remodeling, myofiber denervation, motor unit loss, and reductions in muscle mass that contribute to muscle weakness (13). Together, these findings identify Klotho as an important regulator of skeletal muscle maintenance, regeneration, and remodeling, but the mechanisms by which it protects dystrophic muscle remain incompletely understood.

In the present study, we tested the hypothesis that Klotho modulates dystrophic pathology through effects on muscle injury and regenerative responses. Using the diaphragm, a severely affected muscle exhibiting progressive pathology (14, 15), we assessed sarcolemmal damage, regeneration, myofiber remodeling, and fibrosis across the acute, reparative, established, and advanced stages of disease. We further determined the effects of Klotho on skeletal muscle contractile function and susceptibility to contraction-induced injury. Finally, we investigated potential mechanisms underlying Klotho-mediated protection, including alterations in utrophin and associated protein localization, muscle fiber-type composition, oxidative stress, and apoptosis.

## Material and methods

### Mice

C57BL/10ScSn/J (wild-type) mice and C57BL/10ScSn-*Dmd^mdx^*/J mice (*mdx*) were obtained from The Jackson Laboratory (Bar Harbor, ME) and maintained using standard breeding schemes. Generation of the EFmKL46 Klotho transgenic *mdx* line has been described previously (9, 16). Transgene expression was confirmed by PCR. Consistent with the X-linked inheritance of DMD, all experimental animals were male and studied between 1 and 18 months of age. All procedures were approved by the Indiana University School of Medicine Institutional Animal Care and Use Committee and were conducted in accordance with federal regulations and Association for Assessment and Accreditation of Laboratory Animal Care International guidelines. Body composition (EchoMRI-700; EchoMRI, Houston, TX, USA), forelimb grip strength, and diaphragm contractile function were assessed in 3– to 4-month-old male mice.

### Fore-limb grip strength analysis

Fore-limb grip strength was assessed using a grip strength meter (Bioseb Grip Strength Test, Model EB1-BIO-GS4; Bioseb, Pinellas Park, FL, USA) following TREAT-NMD recommendations (17). Mice grasped a horizontal metal grid with their forelimbs and were gently pulled backward until grip release, at which point peak force was recorded. Five trials were performed with 1-min rest intervals, and the average value was normalized to body weight. All assessments were conducted by a blinded investigator.

### Ex vivo diaphragm force measurements

Immediately following euthanasia, the diaphragm was excised en bloc with the lower rib cage and placed in oxygenated (95% O /5% CO) Krebs Ringer buffer. A ∼4-mm-wide diaphragm strip containing the rib and central tendon attachments was dissected along the longitudinal fiber axis and mounted using custom rib and tendon clamps based on a previously described design (18). The preparation was suspended vertically between platinum electrodes in an oxygenated tissue bath maintained at 37°C, with the central tendon attached to the force transducer and the rib secured to a fixed post. Following equilibration and determination of optimal muscle length (L), contractile function was assessed using a 305B dual-mode servomotor transducer (Aurora Scientific, Aurora, ON, Canada) controlled by Dynamic Muscle Control software (v3.12; Aurora Scientific). Single-twitch contractions were used to measure specific twitch force (sPt), time to peak tension (TPT), and half-relaxation time (½RT). The force-frequency relationship was assessed from 1-160 Hz, and maximum specific tetanic force (sPo) was determined. Susceptibility to contraction-induced injury was evaluated by repeated eccentric contractions, and force loss was expressed relative to the initial contraction. Following testing, muscles were pinned at resting length and incubated with 0.2% Procion Red (404365; MilliporeSigma) in Krebs Ringer solution for 60 min. Muscles were washed, blotted dry, and cleared of rib and connective tissue before determination of muscle mass. Muscle cross-sectional area was calculated from muscle mass and L, and absolute force was normalized and expressed as specific force (N/cm²). Data were analyzed using Dynamic Muscle Analysis (DMA v3.12) and DMA High Throughput (v2.0) software (Aurora Scientific). All physiological testing and force analyses were performed by an investigator blinded to genotype.

### RNA isolation and quantitative real time PCR (qRT-PCR)

RNA isolation and qRT-PCR were performed on diaphragm muscle as previously described (19). Primers were designed in-house and synthesized by MilliporeSigma (Table 1). Primer specificity was confirmed by agarose gel electrophoresis and melt curve analysis. Efficiencies estimated from standard curves ranged from 90–110%. Relative transcript abundance was normalized to the geometric mean of the reference genes *Hagh* and *Tpt1*. Expression levels in WT control samples were set to 1, and expression in *mdx* and *mdx*-Tg(KL) mice were expressed relative to this value. Experiments were performed in accordance with established guidelines for experimental design, normalization, and analysis (20, 21).

### Immunofluorescence

Transverse diaphragm cross-sections were blocked in phosphate-buffered saline (PBS) containing 0.1% Tween 20 and 5-10% normal goat or donkey serum. Sections were immunolabeled with antibodies against laminin (1:200; sc-59854), α-dystroglycan (1:50; sc-73586), and β-dystroglycan (1:50; sc-33701) (Santa Cruz Biotechnology); utrophin (1:10; NCL-DRP2) (Leica Biosystems); cleaved caspase-3 (1:600; CST-9661) (Cell Signaling Technology); and myosin heavy chain (MyHC) isoforms type I (1.2 μg/mL; BA-D5), type IIa (0.64 μg/mL; SC-71), type IIx (0.23 μg/mL; 6H1-Xi), and eMyHC (0.45 μg/mL; F1.652) (Developmental Studies Hybridoma Bank). Sections were subsequently incubated with fluorochrome-conjugated secondary antibodies against mouse IgG1 (A21121), mouse IgG2b (A21242), mouse IgM (A21044), and rabbit IgG (A21093) (Invitrogen), as well as rabbit IgG (711-585-152), mouse IgG (715-585-151), and goat IgG (705-585-003) (Jackson ImmunoResearch). In addition, superoxide was detected in freshly cut sections incubated with 5 μmol/L dihydroethidium (DHE; Cayman Chemicals) for 30 min at 37°C. Apoptotic cells were detected by terminal deoxynucleotidyl transferase-mediated dUTP nick-end labeling (TUNEL) using the In Situ Cell Death Detection Kit (Roche Diagnostics GmbH). Tissues were stained with DAPI to visualize nuclei and mounted using Prolong Gold (Invitrogen).

### Immunohistochemistry

For immunohistochemical assessment of oxidative damage, paraffin-embedded sections were stained for 4-hydroxynonenal (4-HNE; 1:50; ab46545) (Abcam) and 8-hydroxy-2′-deoxyguanosine (8-OHdG; 1:200; sc-66036) (Santa Cruz Biotechnology). Sections were deparaffinized, rehydrated, and subjected to antigen retrieval in citrate-EDTA buffer at 96°C for 20 min. Endogenous peroxidase activity was quenched with 0.3% hydrogen peroxide before blocking with 2% donkey serum for 60 min at room temperature. Sections were incubated with primary antibodies overnight at 4°C, followed by biotinylated secondary antibodies against rabbit IgG (711-065-152) (Jackson ImmunoResearch) or mouse IgG (PK2200) (Vector Laboratories) for 1 h at room temperature. Signal was developed using the ImmPACT DAB Substrate Kit (SK-4105) (Vector Laboratories), after which sections were counterstained with hematoxylin, rehydrated, and mounted.

### Picrosirius red staining

Cryosections were fixed in 4% paraformaldehyde for 30 min, rinsed in running distilled water for 5 min, and incubated in 10% phosphomolybdic acid for 3 min. After a brief rinse in distilled water, sections were stained with Picrosirius Red solution (0.1% Direct Red in 1.3% picric acid) (MilliporeSigma) for 60 min. Sections were subsequently rinsed twice in 0.5% acetic acid, dehydrated through three changes of 100% ethanol, cleared in xylene for 5 min, and mounted with Cytoseal XYL (Epredia).

### Microscopy and analysis

Sections were visualized using a Zeiss AxioObserver 7 microscope equipped with a motorized stage, Zen Blue 3.3 software, and Axiocam 105 (color) and Axiocam 506 (monochrome) cameras. Images were deidentified prior to analysis, and all image quantification was performed by investigators blinded to genotype. Cell boundaries and nuclei were identified by laminin and DAPI staining, respectively, to quantify myofiber cross-sectional area (CSA) and centrally-nucleated fibers (CNFs). CSA was measured on ≥300 fibers per section, and CNFs were expressed as the proportion of fibers containing at least one centrally located nucleus. Sarcolemmal injury was assessed on WGA-stained sections immunolabeled with fluorochrome-conjugated anti-mouse IgG and quantified as the proportion of IgG+ myofibers per tissue area. Similarly, sarcolemmal injury following ex vivo eccentric contraction-induced injury was quantified as the proportion of Procion Red+ myofibers. Regeneration was evaluated by determining the percentage of eMyHC+ myofibers. Fibrosis was quantified from Sirius Red-stained sections using the ImageJ color threshold function and expressed as the proportion of Sirius Red-positive area relative to total tissue area. Muscle fiber-type composition was assessed as the proportion of fibers expressing MyHC type I, IIa, IIx, I/IIa, IIa/IIx, or no detectable MyHC isoform across ≥5 representative fields encompassing >0.5 mm² of tissue area. For utrophin analysis, the entire diaphragm cross-section was evaluated, and fibers exhibiting continuous circumferential sarcolemmal staining were expressed as a percentage of total fibers. Serial sections stained for utrophin and α– or β-dystroglycan were used to assess localization of these proteins within corresponding fibers.

For oxidative stress analysis, DAPI+ nuclei were segmented using Cellpose (v2.2.3) (22). Nuclear regions of interest (ROIs) were generated using the LabelsToRois plugin and applied to the original DHE images for quantification of nuclear fluorescence intensity in ImageJ. Lipid peroxidation was quantified from 4-HNE-positive staining using ImageJ threshold analysis and expressed as mean gray value. DNA oxidative damage and apoptosis were quantified as the percentage of nuclei positive for 8-OHdG, cleaved caspase-3, or TUNEL labeling. Quantification was performed on ≥6 fields of view encompassing >0.35 mm² of tissue area.

## Statistics

All data are presented as means ± SD. All statistical analysis were conducted in Prism 11.1.0 (GraphPad Software). Prior to analysis, statistical outliers were identified using Grubbs’ outlier test. Statistical significance was assessed by unpaired two-tailed *t*-test, one-way or two-way ANOVA, including repeated measures ANOVA where appropriate, followed by multiple-comparisons testing. Differences with a *P* value < 0.05 were considered statistically significant.

## Results

### Klotho expression is reduced in the dystrophic diaphragm and transgenic overexpression improves muscle strength

Previous studies demonstrated markedly reduced *Kl* expression in dystrophic quadriceps (9). We therefore determined whether a similar reduction occurs in the dystrophic diaphragm. Consistent with previous reports, quadriceps *Kl* mRNA expression was reduced by approximately 70% in 1-month-old *mdx* mice compared with WT controls. We further identified a significant 32% reduction in diaphragm *Kl* expression (Fig. 1A). qRT-PCR confirmed elevated diaphragm *Kl* mRNA expression in *mdx-*Tg(KL) mice relative to *mdx* controls, confirming transgene expression in the diaphragm (Fig. 1B). We next characterized the systemic phenotype of 3– to 4-month-old mice by assessing body mass, body composition, and grip strength. No differences in body mass, lean mass, or fat mass were observed between *mdx* and *mdx-*Tg(KL) mice (Fig. 1C). Nevertheless, *mdx-*Tg(KL) mice demonstrated a 19% greater absolute and 37% greater normalized grip strength than *mdx* controls (Fig. 1D). These findings indicate that *Kl* overexpression improves grip strength independent of differences in body mass or body composition.

**Figure 1:**
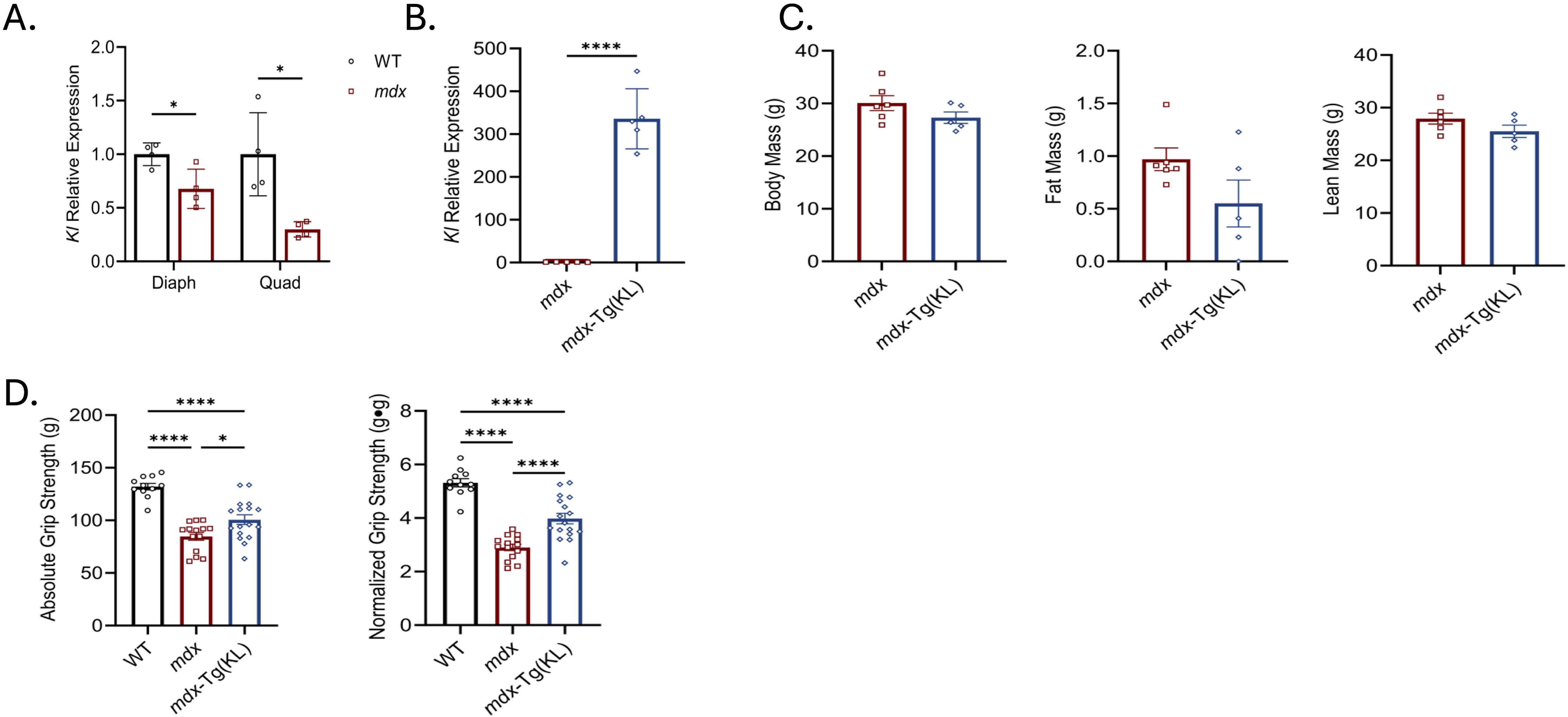
Klotho expression is reduced in dystrophic diaphragm muscle, and transgenic overexpression improves muscle strength. (A) qRT-PCR analysis of *Kl* mRNA expression in diaphragm and quadriceps from 1-month-old WT and *mdx* mice (*n =* 4/group). (B) qRT-PCR confirmation of increased diaphragm *Kl* mRNA expression in *mdx*-Tg(KL) mice relative to *mdx* controls at 3 months of age (n = 5/group). (C) Body mass, lean mass, and fat mass assessed by EchoMRI in 3-month-old *mdx* and *mdx*-Tg(KL) mice (n = 5/group). (D) Forelimb grip strength measured as absolute force and normalized to body weight in 3-month-old mice (n = 11-17/group). Data are presented as mean ± SD. Statistical significance was determined by two-tailed t-test (A, B, D) or one-way ANOVA followed by Tukey’s multiple-comparisons test (C). \**P* < 0.05, \*\*\*\**P* < 0.0001.

### Klotho overexpression reduces sarcolemmal damage and pathological remodeling in the dystrophic diaphragm

To determine whether *Kl* overexpression influences the progression of dystrophic pathology, we evaluated histological indices of muscle injury, regeneration, and remodeling in the diaphragm across the acute onset (1 month), progressive (3 and 12 months), and advanced (18 months) stages of disease. Compared with *mdx* controls, *mdx*-Tg(KL) mice exhibited 68%, 44%, and 72% fewer IgG+ fibers at 1, 3, and 18 months of age, respectively (Fig. 2A). Consistent with reduced injury-induced regenerative activity, eMyHC-positive fibers were reduced by 65%, 69%, and 33% at 1, 3, and 18 months of age, respectively (Fig. 2B). The proportion of CNFs was 66% lower in *mdx-*Tg(KL) mice at 1 month of age, consistent with reduced early myofiber injury, although differences were not observed at later time points (Fig. 2C).

**Figure 2:**
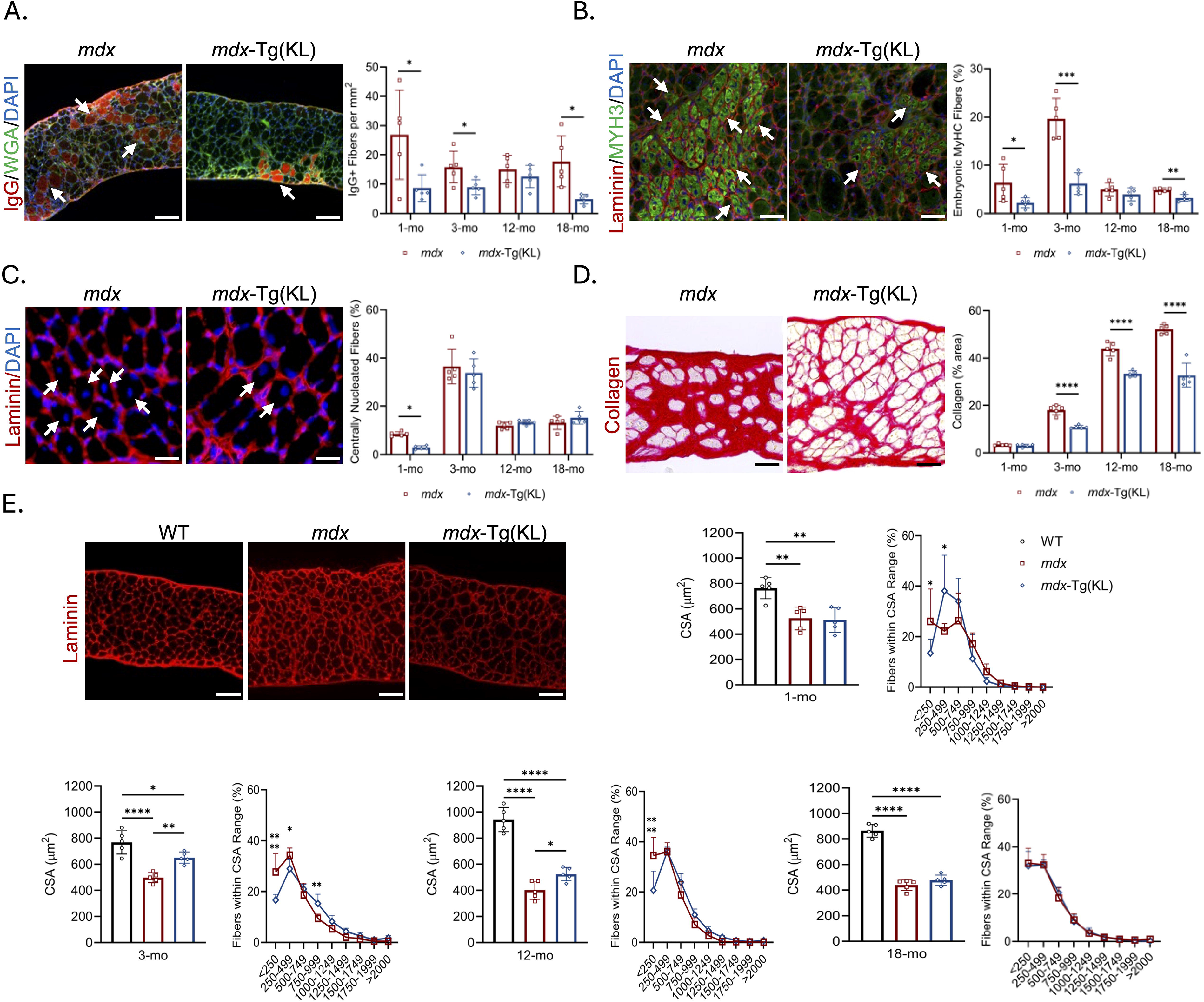
Klotho transgene expression reduces sarcolemmal damage and attenuates pathological remodeling in the dystrophic diaphragm. (A) Representative diaphragm cross-sections from 3-month-old *mdx* (left) and *mdx*-Tg(KL) (right) mice stained with wheat germ agglutinin (WGA; green) and immunolabeled for IgG (red) to assess sarcolemmal injury. Scale bar = 100 μm. Sarcolemmal injury quantified as the proportion of IgG-positive myofibers per area. (B) Representative diaphragm cross-sections from 3-month-old *mdx* (left) and *mdx*-Tg(KL) (right) mice immunolabeled for embryonic myosin heavy chain (eMyHC; green) and laminin (red). Scale bar = 50 μm. Quantification of the percent of myofibers expressing eMyHC. (C) Representative diaphragm cross-sections from 1-month-old *mdx* (left) and *mdx*-Tg(KL) (right) mice immunolabeled for laminin (red) and stained with DAPI (blue) to identify centrally nucleated fibers (arrow). Scale bar = 25 μm. Quantification of centrally nucleated fibers (CNFs) in diaphragm muscles from *mdx* and *mdx*-Tg(KL) mice at 1, 3, 12, and 18 months of age. (D) Representative diaphragm cross-sections from 18-month-old *mdx* (left) and *mdx*-Tg(KL) (right) mice stained with Sirius Red to visualize collagen deposition. Scale bar = 50 μm. Fibrotic area quantified as the proportion of Sirius Red-positive area. (E) Representative diaphragm cross-sections from 3-month-old WT, *mdx*, and *mdx*-Tg(KL) mice immunolabeled for laminin (red). Scale bar = 100 μm. Mean myofiber cross-sectional area (CSA; top) and fiber size distribution (bottom) in diaphragm muscle from WT, *mdx*, and *mdx*-Tg(KL) mice at 1, 3, 12, and 18 months of age. Data are presented as mean ± SD (n = 5/group). Statistical significance was determined by two-tailed t-test (A-D) or one-way ANOVA followed by Tukey’s multiple-comparisons test (E). \**P* < 0.05, \*\**P* < 0.01, \*\*\**P* < 0.001, \*\*\*\**P* < 0.0001.

Collagen deposition increased in the *mdx* diaphragm between 1 and 18 months, consistent with progressive fibrotic remodeling. *Kl* transgene expression significantly reduced collagen deposition by 40%, 24%, and 27% at 3, 12, and 18 months, respectively (Fig. 2D). qRT-PCR analysis showed reduced expression of profibrotic genes, *Col1a1, Col3a1, Col5a3,* and *Fn1* in *mdx-*Tg(KL) mice (Supplemental Figure 1). Effects of Klotho on myofiber size were dependent on disease stage. At 1 month, mean CSA was similar between genotypes, although *mdx*-Tg(KL) diaphragms had a lower proportion of small fibers (<250 µm²). As disease progressed, *Kl* overexpression was associated with larger diaphragm fibers, with mean CSA increased by 31% at both 3 months and 12 months, accompanied by a reduced prevalence of small fibers compared with *mdx* controls (Fig. 2E). These differences were no longer evident at 18 months of age.

Together, these findings show that *Kl* overexpression reduces sarcolemmal damage throughout disease progression and is accompanied by reduced regenerative activity, attenuated fibrosis and improved myofiber morphology. The temporal separation of these effects, with reductions in sarcolemmal injury preceding improvements in fibrosis and fiber morphology, is consistent with early membrane protection contributing to later remodeling benefits.

### Improved diaphragm function and resistance to contraction-induced injury in mdx-Tg(KL) mice

Given the attenuation of sarcolemmal damage and pathological remodeling during the progressive stage of disease, we next evaluated ex vivo diaphragm contractile properties in 3– to 4-month-old mice. Specific twitch force (sPt) was 50% lower in *mdx* mice than in WT controls and was not altered by *Kl* transgene expression (Fig. 3A). TPT and ½RT were shorter in *mdx* mice compared with WT controls (Fig. 3B, C). Klotho overexpression partially normalized both measures toward WT values, consistent with improved contractile kinetics. Maximum sPo was reduced in *mdx* mice and did not differ between *mdx* and *mdx-*Tg(KL) mice (Fig. 3D). Although Klotho overexpression did not alter sPo, *mdx*-Tg(KL) diaphragms generated greater force at high stimulation frequencies, resulting in an upward shift in the force-frequency relationship (Fig. 3E).

**Figure 3:**
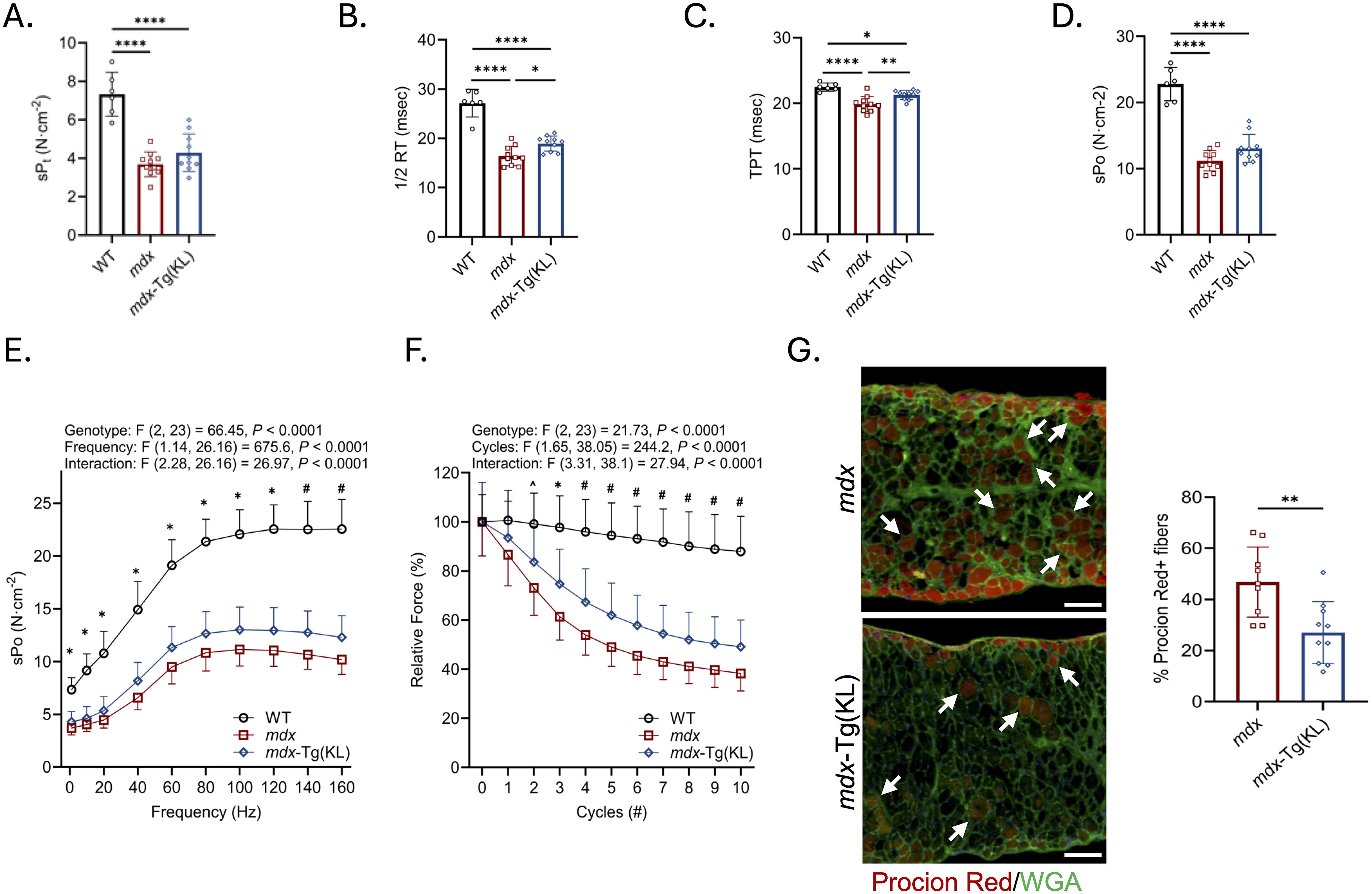
Transgenic Klotho expression enhances diaphragm function and protects against contraction-induced injury in diaphragms from 3– to 4-month-old mdx mice. Quantification of (A) specific twitch force (sPt), (B) half-relaxation time (½RT), (C) time to peak tension (TPT), and (D) maximum specific tetanic force (sPo). (E) Force-frequency relationship generated from stimulation frequencies of 1, 10, 20, 40, 60, 80, 100, 120, 140, and 160 Hz. (F) Force loss over 10 repeated eccentric contractions. (G) Representative diaphragm strips following eccentric contraction-induced injury stained with Procion Red (red) and wheat germ agglutinin (WGA; green) to assess membrane damage. Scale bar = 100 μm. Data are presented as mean ± SD. WT (n = 6) and *mdx* and *mdx*-Tg(KL) mice (n = 10/group). Statistical significance was determined by one-way ANOVA followed by Tukey’s multiple-comparisons test (A-D), two-way repeated measures ANOVA followed by Tukey’s multiple-comparisons test (E-F), or two-tailed *t*-test (G). For panels A-D and G: * *P* < 0.05, \*\**P* < 0.01, \*\*\*\**P* < 0.0001. For panels E-F, \**P* < 0.05, WT different from *mdx* and *mdx*-Tg(KL); ^*P* < 0.05, WT different from *mdx* only; ^#^*P* < 0.05, all groups different.

To determine whether the reductions in muscle injury observed in *mdx*-Tg(KL) mice were accompanied by greater resistance to contraction-induced damage, we assessed force loss over ten eccentric contractions. Diaphragms from *mdx* mice exhibited marked force loss beginning after two eccentric contractions relative to WT. Force loss was significantly attenuated in *mdx*-Tg(KL) diaphragms compared with *mdx* controls. After four eccentric contractions and throughout the remainder of the protocol, force deficits remained intermediate between WT and *mdx* mice, suggesting partial protection from contraction-induced damage (Fig. 3F). Immediately following contractile testing, diaphragm strips were incubated with Procion Red to assess membrane damage. Consistent with decreased contraction-induced injury, *mdx*-Tg(KL) diaphragms exhibited 42% fewer Procion Red+ fibers than *mdx* controls (Fig. 3G). Collectively, these findings demonstrated that Klotho overexpression improves diaphragm function and resistance to contraction-induced injury in *mdx* mice.

### Enhanced sarcolemmal localization of utrophin and dystroglycan with Klotho overexpression in the mdx diaphragm

Because *mdx*-Tg(KL) mice exhibited reduced sarcolemmal damage and greater resistance to contraction-induced injury, we examined whether these protective effects were associated with increased sarcolemmal localization of utrophin. Utrophin is a dystrophin homolog capable of stabilizing the dystrophin-associated protein complex (DAPC) in dystrophin-deficient muscle (23). As expected, WT diaphragms showed prominent sarcolemmal α-dystroglycan (IIH6C4) and β-dystroglycan localization, whereas utrophin staining was concentrated mainly at neuromuscular junctions, with little or no sarcolemmal labeling (Supplemental Figure 2). In *mdx* diaphragms, utrophin staining was weak and discontinuous, with limited circumferential sarcolemmal localization. By contrast, *mdx*-Tg(KL) diaphragms had a greater prevalence of myofibers with strong, continuous sarcolemmal utrophin staining (Fig. 4A). The prevalence of fibers with intact sarcolemmal utrophin localization was 83% greater in *mdx*-Tg(KL) diaphragms than in *mdx* controls (Fig. 4A).

**Figure 4:**
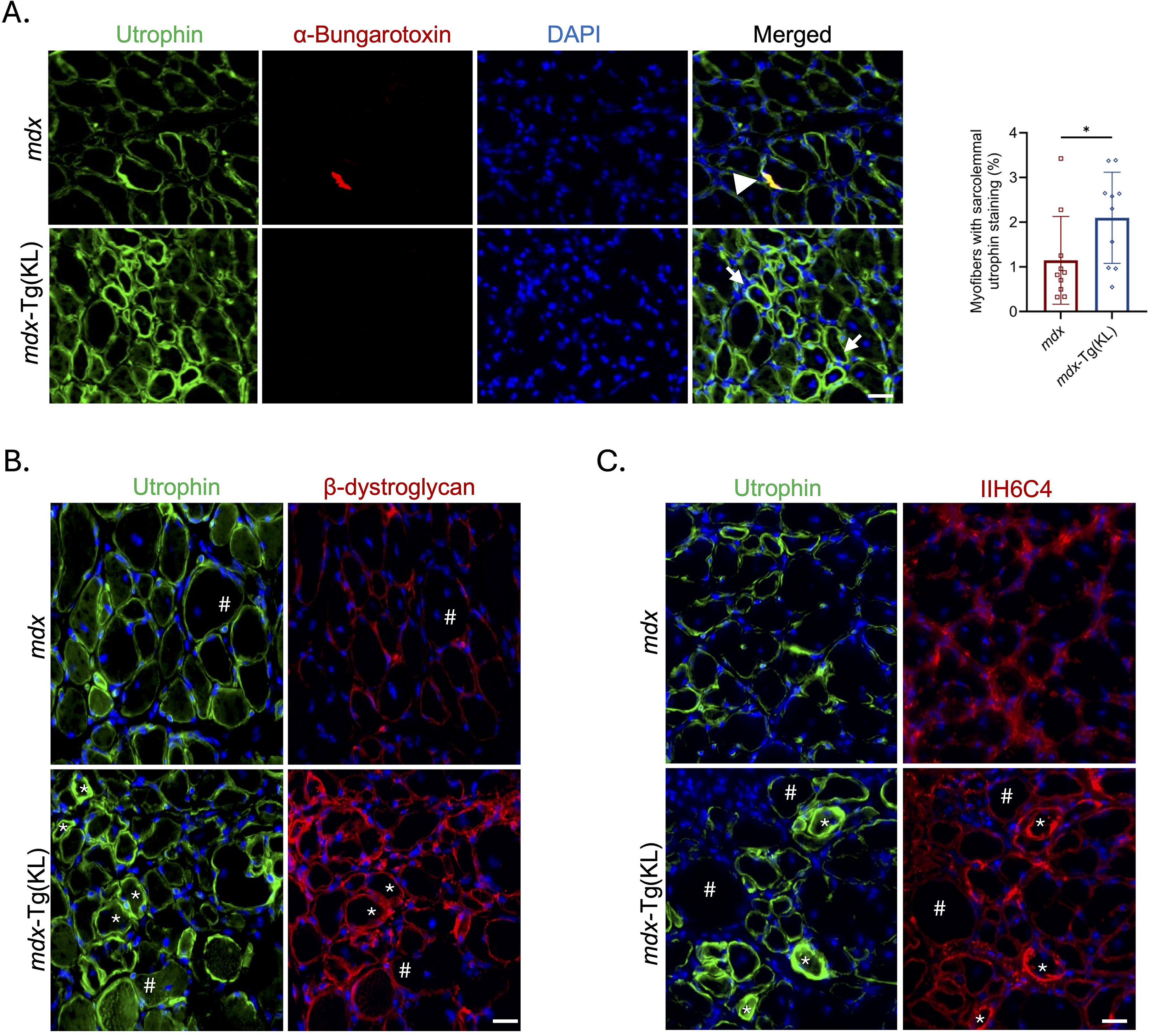
Klotho transgene expression enhances sarcolemmal localization of utrophin and dystroglycans in the mdx diaphragm. (A) Representative diaphragm cross-sections from 3-month-old *mdx* and *mdx*-Tg(KL) mice immunolabeled for utrophin (green). Neuromuscular junctions were identified with α-bungarotoxin (red), and nuclei were counterstained with DAPI (blue). White arrowheads indicate neuromuscular junctions, and white arrows indicate sarcolemmal utrophin localization. Scale bar = 20 μm. Quantification of the percentage of myofibers exhibiting continuous sarcolemmal utrophin localization (n = 10/group). (B) Serial diaphragm sections from *mdx* and *mdx*-Tg(KL) mice immunolabeled for utrophin and β-dystroglycan. (C) Serial diaphragm sections from *mdx* and *mdx*-Tg(KL) mice immunolabeled for utrophin and α-dystroglycan (IIH6C4). DAPI (blue) was used to visualize nuclei. Asterisks indicate corresponding myofibers exhibiting strong sarcolemmal localization of both proteins, whereas hash symbols indicate corresponding myofibers with weak sarcolemmal labeling. Scale bar = 20 μm. Data are presented as mean ± SD. Statistical significance was determined by two-tailed *t*-test. *P* < 0.05.

Because utrophin interacts directly with β-dystroglycan to stabilize the DAPC at the sarcolemma, we next examined whether increased sarcolemmal utrophin localization was associated with enhanced sarcolemmal localization of dystroglycans. In serial sections, fibers demonstrating strong circumferential sarcolemmal utrophin staining also showed prominent β-dystroglycan labeling, whereas fibers lacking sarcolemmal utrophin showed weaker β-dystroglycan labeling (Fig. 4B). Similarly, increased sarcolemmal α-dystroglycan was observed in corresponding regions of *mdx*-Tg(KL) diaphragms (Fig. 4C). Together, these findings suggest that Klotho overexpression promotes sarcolemmal localization of utrophin and dystroglycans, supporting improved stabilization of membrane-associated complexes as a potential mechanism underlying protection of the dystrophic diaphragm.

### Klotho overexpression increases type I fiber abundance in the dystrophic diaphragm

Because oxidative fibers express higher levels of utrophin and exhibit greater resistance to contraction-induced injury (24–27), we next examined whether Klotho overexpression alters diaphragm fiber-type composition. Analysis of MyHC isoform expression revealed that *Kl* transgene expression increased the proportion of type I fibers by approximately 3.2-fold compared with *mdx* controls, whereas the proportions of type IIa, IIx, hybrid, and unlabeled fibers were unchanged (Fig. 5). These findings indicate that Klotho overexpression promotes a shift toward a slow fiber-type profile, a phenotype previously associated with greater utrophin expression and resistance to contraction-induced injury (26, 28).

**Figure 5:**
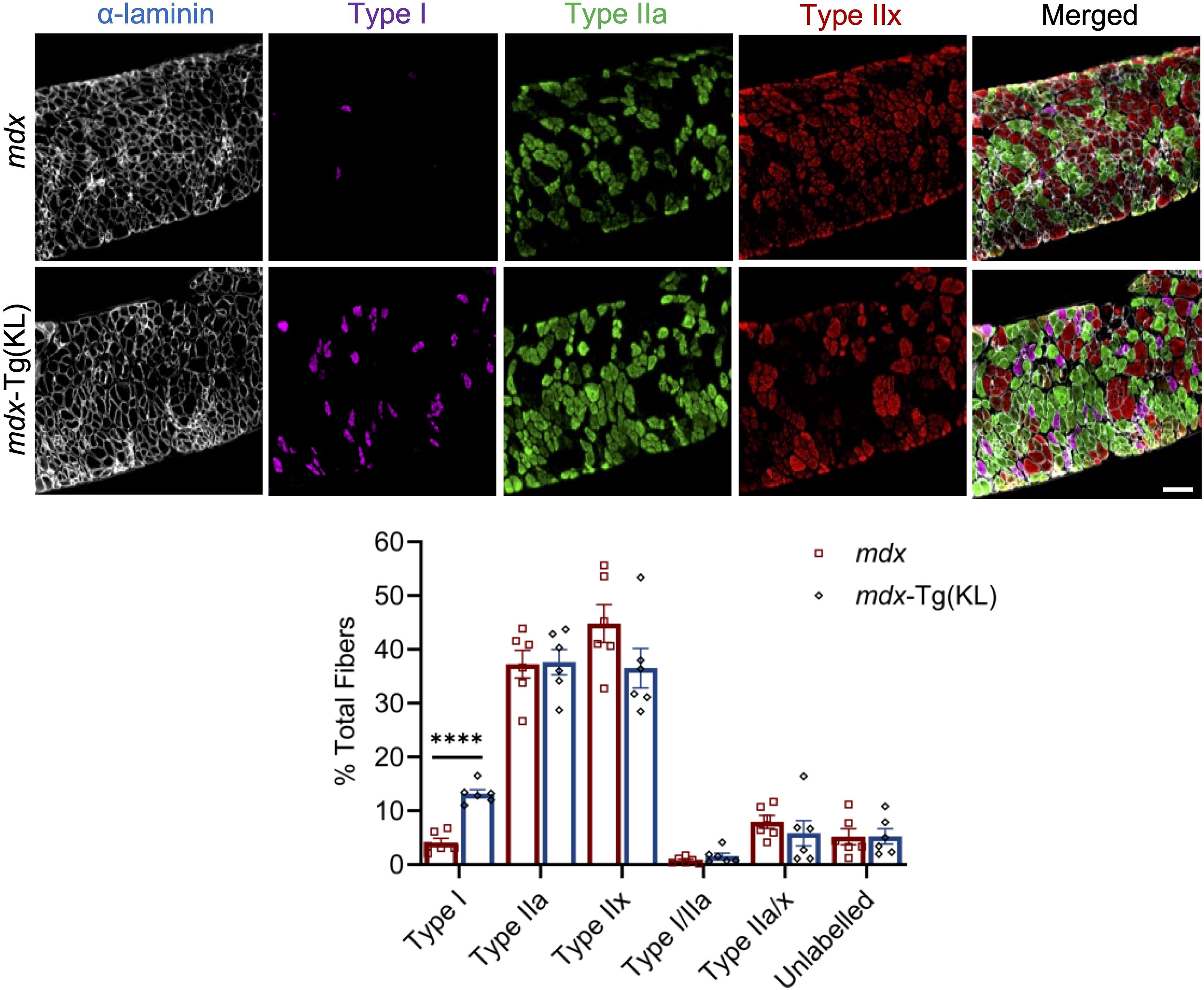
Klotho transgene expression increases type I fiber abundance in the dystrophic diaphragm. Representative transverse diaphragm sections from *mdx* and *mdx*-Tg(KL) mice immunolabeled for laminin (white), MyHC type I (magenta), MyHC type IIa (green), and MyHC type IIx (red). Scale bar = 50 μm. Quantification of diaphragm fiber-type composition (n = 6/group). Data are presented as mean ± SD. Statistical significance was determined by two-tailed t-test. ****P < 0.0001.

### Klotho transgene expression mitigates oxidative stress and apoptosis in mdx mice

Given the reductions in sarcolemmal damage and contraction-induced injury observed in *mdx*-Tg(KL) mice, we assessed oxidative stress and associated cellular damage in the diaphragm. Superoxide was first assessed by DHE fluorescence. DHE fluorescence intensity was markedly elevated in *mdx* diaphragms but was 75% lower in *mdx-*Tg(KL) diaphragms (Fig. 6A). Consistent with reduced lipid peroxidation, 4-HNE staining intensity was elevated in *mdx* diaphragms relative to WT controls and similarly reduced by 76% in *mdx-*Tg(KL) mice (Fig. 6B). Similarly, the proportion of nuclei positive for oxidative DNA damage marker 8-hydroxy-2′-deoxyguanosine (8-OHdG) was increased in *mdx* diaphragms relative to WT controls and was reduced by 19% in *mdx*-Tg(KL) mice (Fig. 6C). Because oxidative stress promotes cellular injury and triggers apoptosis in dystrophic muscle (29, 30), we next assessed apoptotic markers. Compared with *mdx* controls, *Kl* overexpression reduced the proportion of TUNEL+ nuclei by 71% and cleaved caspase-3+ nuclei by 94% (Fig. 6D, E). Collectively, these findings indicate that reduced membrane injury in *mdx-*Tg(KL) mice is accompanied by marked reductions in oxidative stress, damage markers, and apoptosis.

**Figure 6:**
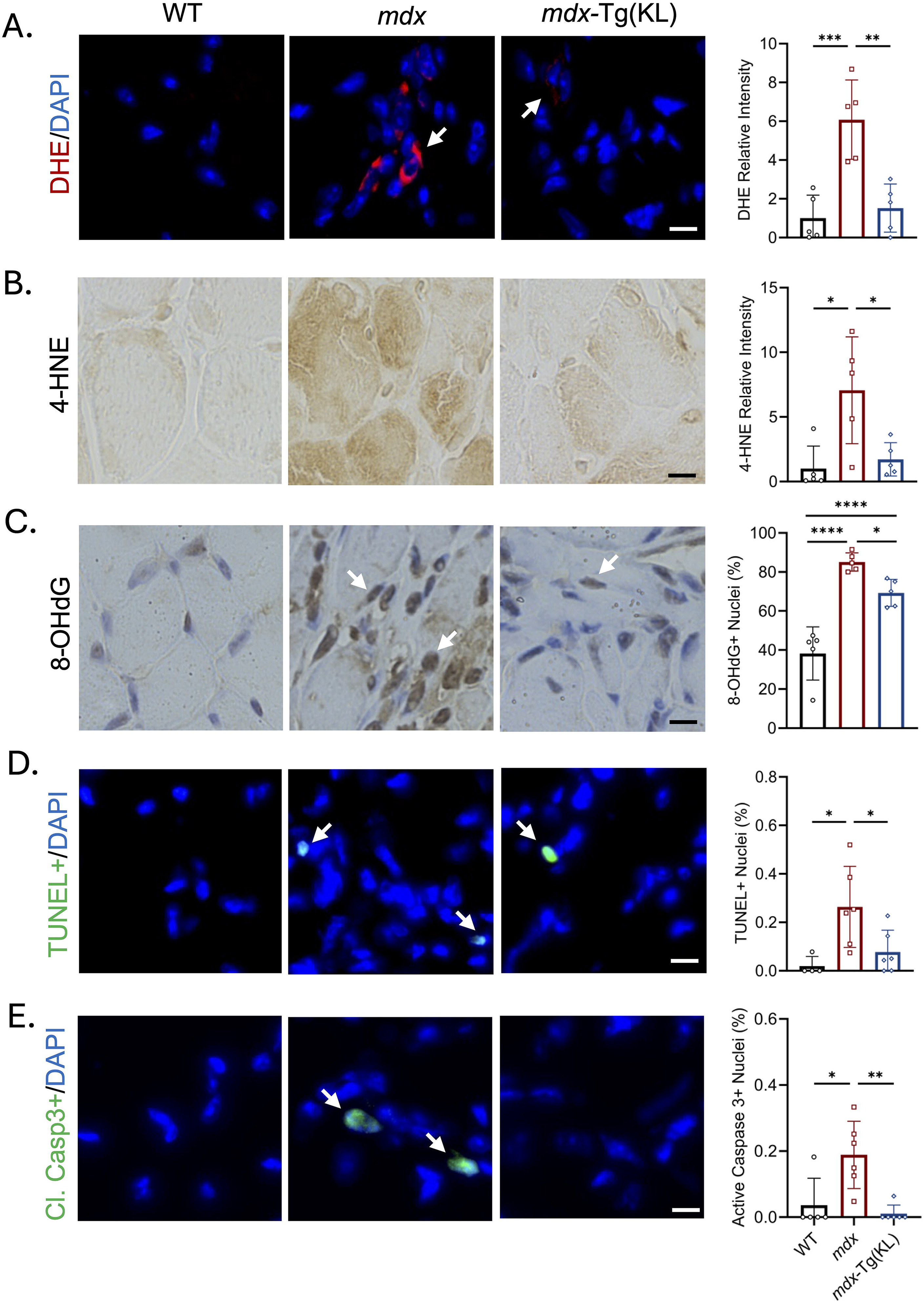
Klotho transgene expression mitigates oxidative stress, oxidative damage and apoptosis in mdx diaphragm muscle. (A-C) Assessment of oxidative stress and oxidative damage in diaphragm sections from 3-month-old WT, *mdx*, and *mdx*-Tg(KL) mice. Representative images of dihydroethidium (DHE) fluorescence (A), 4-hydroxynonenal (4-HNE) staining (B), and 8-hydroxy-2′-deoxyguanosine (8-OHdG) staining (C), with corresponding quantification (n = 5/group). (D-E) Assessment of apoptosis in 3-month-old diaphragm sections. Representative images of terminal deoxynucleotidyl transferase-mediated dUTP nick-end labeling (TUNEL) staining (D) and cleaved caspase-3 staining (E), with corresponding quantification (n = 4-6/group). White arrows indicate positive labeling. Scale bar = 20 μm. Data are presented as mean ± SD. Statistical significance was determined by one-way ANOVA followed by Tukey’s multiple-comparisons test. \**P* < 0.05, \*\**P* < 0.01, \*\*\**P* < 0.001, \*\*\*\**P* < 0.0001.

## Discussion

The present study demonstrates that Klotho overexpression protects the dystrophic diaphragm by preserving sarcolemmal integrity, attenuating pathological remodeling, and improving contractile function. Klotho overexpression reduced sarcolemmal injury throughout disease progression, reduced indices of muscle regeneration, attenuated fibrosis, and preserved myofiber size at intermediate stages of disease. These benefits were accompanied by increased sarcolemmal localization of utrophin and dystroglycans. Transgene expression also increased the proportion of type I oxidative myofibers and reduced oxidative damage and apoptosis. Functionally, these pathological changes translated into improved diaphragm contractile performance and greater resistance to contraction-induced injury. Together, these findings identify preservation of sarcolemmal integrity and protection from contraction-induced injury as important contributors to the protective effects of Klotho in dystrophic muscle.

The central finding of the present study is that Klotho overexpression reduced sarcolemmal injury across multiple sampled stages of *mdx* dystrophy progression, suggesting that Klotho influences a fundamental process underlying dystrophic membrane injury. As shown by the current findings, this protection was accompanied by greater resistance to mechanical stress, evidenced by reduced contraction-induced muscle force loss and decreased Procion Red uptake following eccentric contractions. Although the mechanisms responsible for these effects remain to be fully defined, increased sarcolemmal localization of utrophin and the DAPC components α– and β-dystroglycan suggest enhanced stabilization of membrane-associated protein complexes that partially compensate for the absence of dystrophin. Utrophin can functionally substitute for several structural roles of dystrophin, and increased sarcolemmal localization of utrophin and associated DAPC components has been linked to improved membrane stability and reduced muscle injury in dystrophic muscle (23, 31, 32). Thus, preservation of sarcolemmal integrity may represent an important and previously unrecognized mechanism contributing to the protective effects of Klotho in muscular dystrophy.

Reduced membrane injury was accompanied by reductions in several downstream manifestations of dystrophic pathology. Recurrent myofiber damage in dystrophic muscles drives cycles of degeneration and regeneration that ultimately contribute to impaired repair, muscle wasting, and progressive fibrosis. Consistent with reduced muscle injury, Klotho overexpression delayed the accumulation of CNFs during the acute phase of pathology and decreased the abundance of eMyHC-expressing myofibers at multiple stages of disease. Importantly, these findings likely reflect a reduced need for regeneration resulting from diminished muscle injury rather than impaired regenerative capacity. Consistent with this interpretation, prior studies showed that Klotho preserves the muscle progenitor cell pool in advanced muscular dystrophy, whereas Klotho deficiency impairs regeneration and Klotho overexpression enhances repair following acute muscle injury (8–12). Taken together, these findings suggest that Klotho may reduce injury-related regenerative demand while supporting the capacity for muscle repair.

Preservation of myofiber size further suggests that Klotho slows the progressive structural deterioration of dystrophic muscle. Previous studies have shown that Klotho, together with its cofactor FGF23, stimulates myoblast proliferation and myotube protein content *in vitro*, suggesting that preservation of myofiber size may reflect both reduced injury and direct effects of Klotho on pathways regulating muscle growth (8, 9, 11). Interestingly, the effects of Klotho on myofiber size were not maintained in the diaphragm at 18 months despite persistent reductions in muscle injury and fibrosis. In contrast, Klotho-mediated increases in fiber size persist in the tibialis anterior muscle through 24 months of age (9). This difference may reflect the substantially greater pathological burden experienced by the diaphragm, which undergoes continuous cycles of injury and remodeling and develops more severe pathology than limb muscles (33). Thus, while the transgene slows pathological remodeling and preserves muscle structure during much of disease progression, its effects on fiber size appear less durable in severely affected muscles.

Klotho overexpression also markedly attenuated fibrotic remodeling, consistent with previous reports in dystrophic skeletal and cardiac muscle (9, 19). Fibrosis is a debilitating feature of DMD progression that impairs force transmission, reduces compliance, and contributes to progressive functional decline (34). In the present study, reductions in fibrosis were accompanied by decreased expression of multiple extracellular matrix genes, including *Col1a1*, *Col3a1*, *Col5a3*, and *Fn1*. Earlier work further demonstrated that transgenic Klotho reduces expression of the profibrotic mediator TGFβ in dystrophic muscles (9). Together, these findings suggest that the antifibrotic effects of Klotho likely occur through a combination of reduced injury and modulation of profibrotic signaling. Because chronic membrane damage is a major driver of fibrotic remodeling in DMD, preservation of sarcolemmal integrity may also indirectly limit activation of pathways that promote extracellular matrix accumulation.

The pathological improvements observed in *mdx*-Tg(KL) mice translated into functional benefits. Most notably, Klotho overexpression markedly reduced susceptibility to contraction-induced injury, as evidenced by lower force loss and reduced Procion Red uptake following eccentric contractions. Enhanced resistance to mechanical stress is consistent with the persistent reduction in sarcolemmal injury observed at multiple sampled stages and supports the conclusion that improved membrane stability contributes directly to the functional benefits of Klotho. Intriguingly, Klotho also increased sarcolemmal localization of utrophin together with α– and β-dystroglycan and increased the abundance of type I oxidative fibers, adaptations that may reflect a coordinated shift toward a more resilient muscle phenotype. Because increased utrophin expression enhances sarcolemmal stability and slow oxidative fibers are relatively resistant to dystrophic pathology (23, 26), these adaptations may have contributed to the reduced susceptibility to contraction-induced injury observed in *mdx*-Tg(KL) mice. Consistent with these adaptations, Klotho also shifted the diaphragm force-frequency relationship upward, resulting in greater specific force production at high stimulation frequencies despite no change in maximal twitch or tetanic force.

In addition to effects on membrane stability and pathological remodeling, Klotho reduced superoxide, oxidative damage, and apoptosis in the dystrophic diaphragm. These effects likely occur secondary to improved sarcolemmal integrity, as chronic membrane injury promotes calcium dysregulation, mitochondrial dysfunction, oxidative stress, and apoptotic signaling in dystrophic muscle (35). Klotho is also a regulator of redox homeostasis (36), suggesting that direct effects on cellular redox pathways may further reinforce these benefits. Together, these findings are consistent with contributions from both improved membrane integrity and Klotho-mediated redox regulation, although their relative roles and temporal sequence remain unclear.

Although Klotho overexpression protected the dystrophic diaphragm across multiple pathological and functional measures, several mechanistic questions remain. Because Klotho was overexpressed systemically, the relative contributions of direct skeletal muscle effects versus indirect systemic actions cannot be distinguished. Moreover, Klotho levels in transgenic mice exceeded those in WT muscle, precluding discrimination between correction of disease-associated Klotho deficiency and gain-of-function effects. Accordingly, tissue-specific manipulation of Klotho will be necessary to define its direct role in dystrophic muscle. Likewise, although increased utrophin/DAPC localization, type I fiber remodeling, and reduced oxidative stress were associated with improved membrane stability and protection from injury, the causal relationships among these adaptations remain unresolved.

Klotho overexpression provides sustained protection against dystrophic diaphragm pathology at multiple sampled disease stages. By reducing sarcolemmal injury and attenuating pathological remodeling, Klotho preserves muscle integrity and enhances resistance to contraction-induced damage. Considered alongside previous studies demonstrating reduced mortality, improved physical performance, preservation of limb muscle structure, and protection against dystrophin-deficient cardiomyopathy in Klotho overexpressing mice, the present findings further establish Klotho as an important modifier of dystrophic disease progression (9, 11, 19). Collectively, these findings identify preservation of sarcolemmal integrity as an important contributor to the protective effects of Klotho in dystrophic muscle.

## Data Availability

The data that support the findings of this study are available on request from the corresponding author.

## Author Contributions

Study conceptualization and design, A.A., J.G.T., and S.S.W.; methodology, acquisition of data, and/or interpretation of data, A.A., C.C., J.F.V., P.S.H., M.W.H., J.G.T., M.K., J.J.B. and S.S.W.; formal analysis, A.A., C.C., J.F.V., P.S.H., J.J.B. and S.S.W.; writing—original draft preparation, A.A. and S.S.W.; writing—review and editing, A.A., C.C., J.F.V., P.S.H., M.W.H., J.G.T., M.K., J.J.B. and S.S.W.; funding acquisition, S.S.W. All authors have read and agreed to the published version of the manuscript.

## Acknowledgements

The authors thank the members of the Indiana University School of Medicine Histology Lab Service Core for their outstanding technical support. This work was supported by the Histology Core of the Indiana Center for Musculoskeletal Health at IU School of Medicine and the Indiana Clinical Translational Sciences Institute (CTSI).

## Supplemental Data

**Supplementary Table 1.**
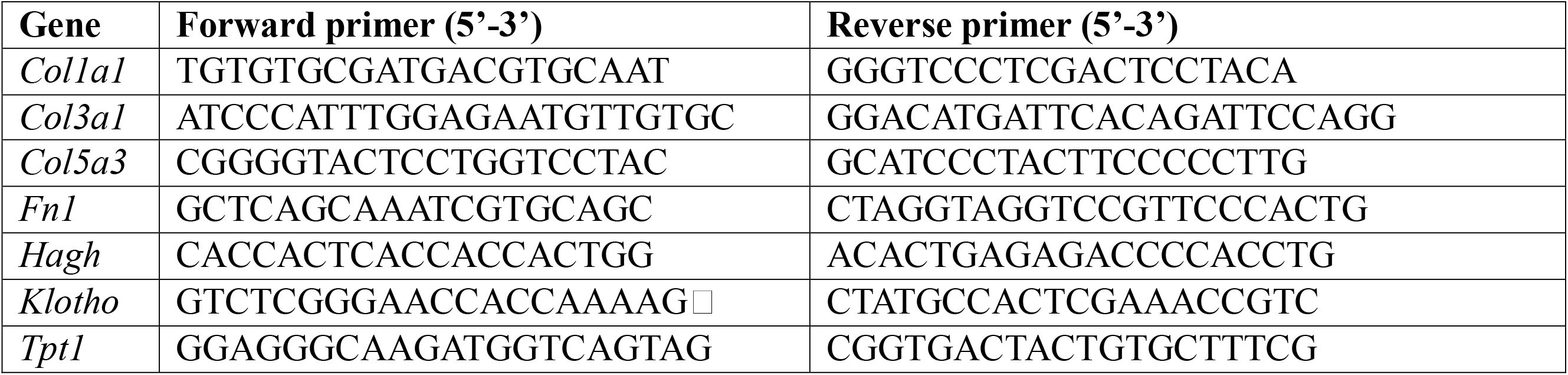
qRT-PCR Primers.

**Supplemental Figure 1:**
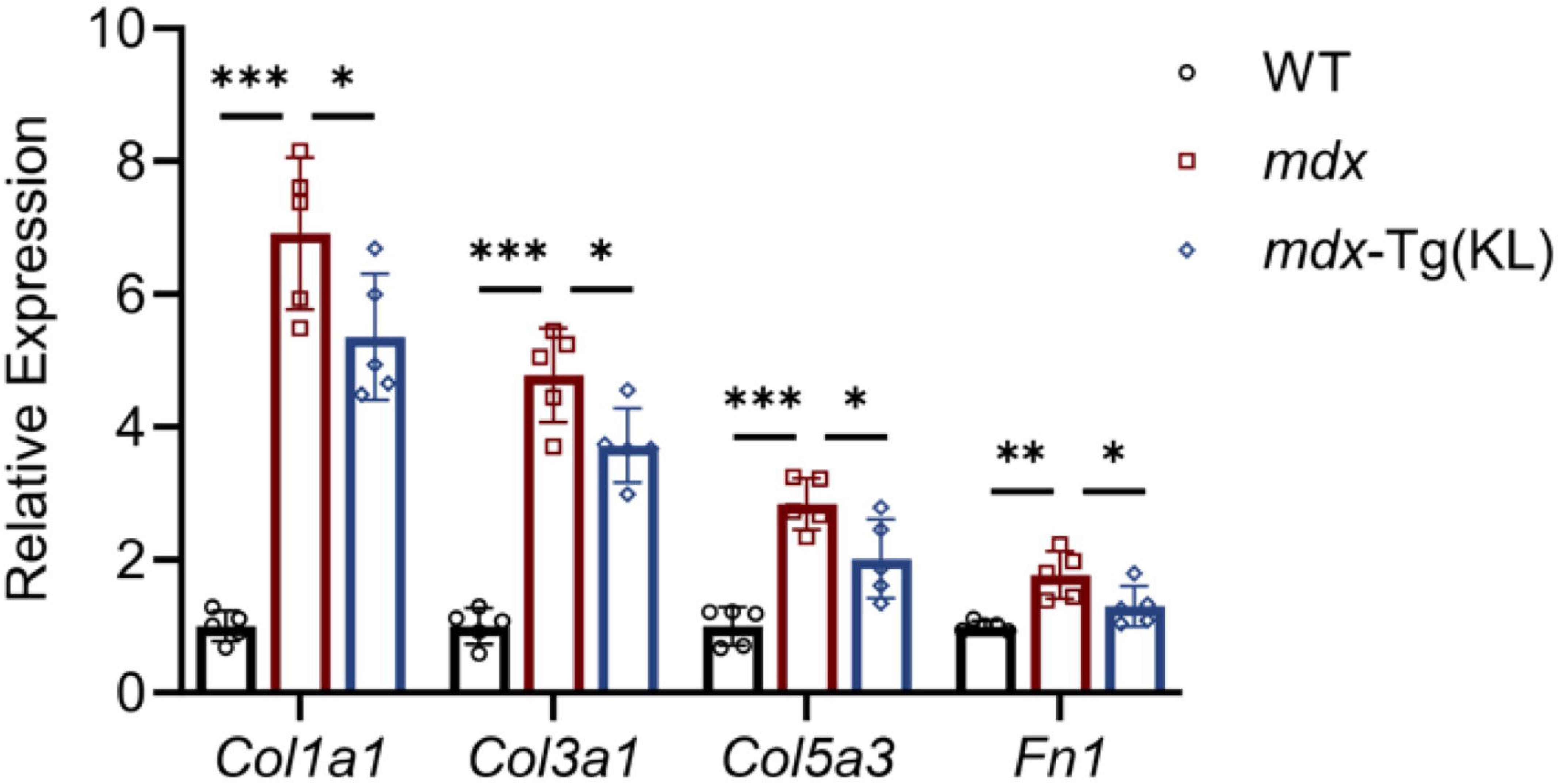
Transgenic Klotho expression reduces pro-fibrotic gene expression in mdx diaphragm muscle. qRT-PCR analysis of *Col1a1*, *Col3a1*, *Col5a3*, and *Fn1* expression in diaphragm muscle from 3-month-old WT, *mdx*, and *mdx*-Tg(KL) mice. Data are presented as mean ± SD (n = 5/group). * P<0.05, **P<0.01, ****P<0.001.

**Supplemental Figure 2:**
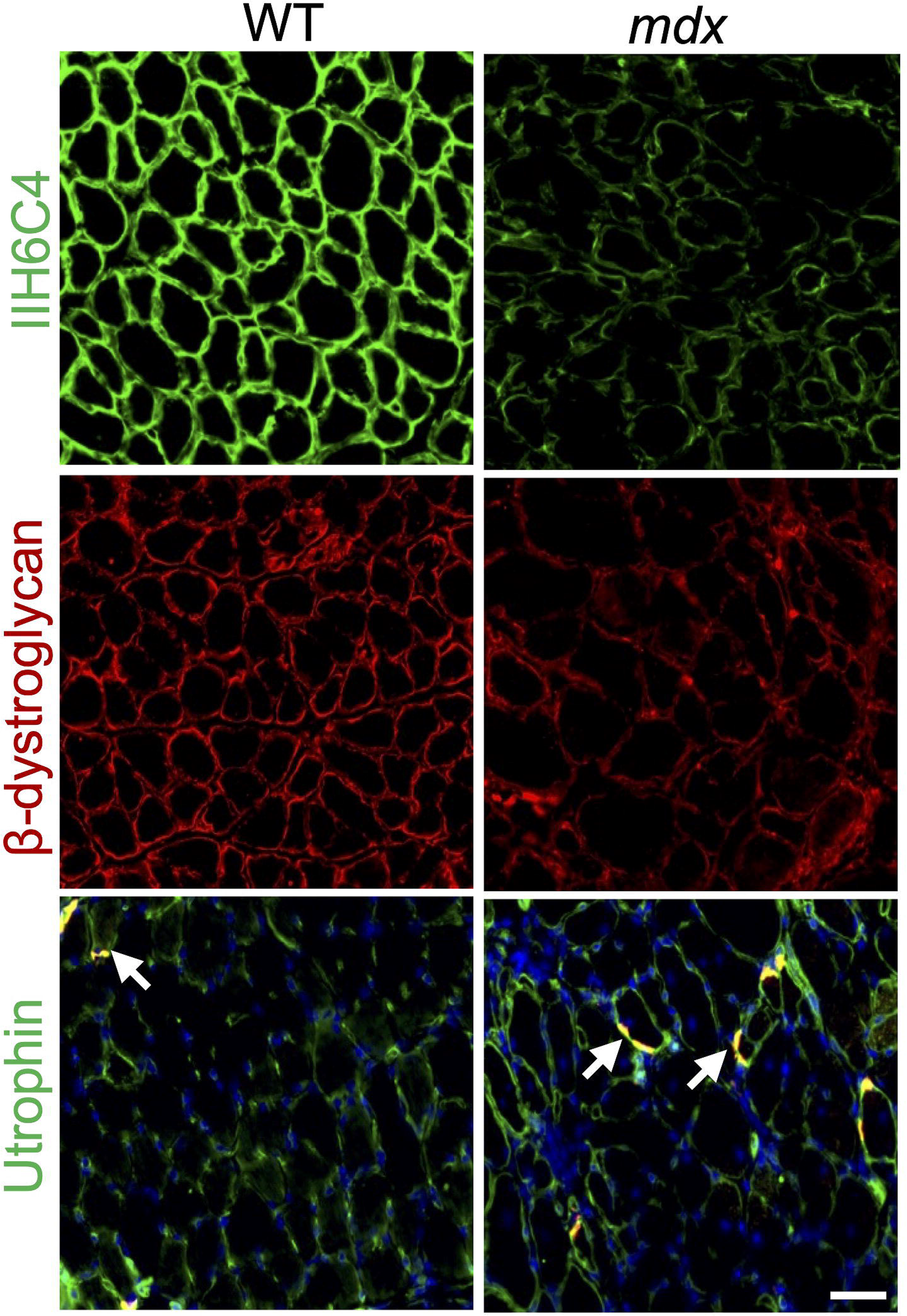
Immunofluorescence characterization of utrophin and dystrophin-associated membrane proteins in WT and mdx diaphragm muscle. Representative diaphragm cross-sections from 3-month-old WT and *mdx* mice immunolabeled for α-dystroglycan IIH6C4 (green) and β-dystroglycan (red). Additional muscle sections were immunolabeled for utrophin (green) and labeled with α-bungarotoxin (red) to identify neuromuscular junctions (NMJs). DAPI (blue) was used to visualize nuclei. White arrowheads indicate NMJ-associated utrophin localization. Bars = 20 µm.

